# Breath-Hold-Evoked Cortical fNIRS for Noninvasive Blood Glucose Estimation Using Interpretable Hemodynamic Features

**DOI:** 10.64898/2026.12.07.772144

**Authors:** Rajesh Mandal, Balaji Jayaprakash

## Abstract

Noninvasive blood glucose assessment remains challenging because glucose-related optical variations are subtle and are confounded by tissue heterogeneity. Conventional glucose measurement requires access to body fluids, either through a needle prick or subcutaneous probes. Here, instead of relying on glucose absorption directly, we use physiological coupling between the glycemic state and vasomotor reactivity dynamics, as manifested in functional near-infrared spectroscopy (fNIRS), to estimate glucose. We use a previously reported wearable fNIRS [1] system for recording hemodynamics during voluntary breath-hold challenges, and a regressor trained on glucose measurements from a finger-prick glucometer for this estimate. We extract temporal, morphological, statistical, spectral, and complexity features from these challenges from 30 healthy participants across 52 sessions and evaluate their associations with blood glucose. We observe that multiple features, particularly temporal descriptors, exhibit significant glucose dependence. Spectral entropy and Hjorth measures reveal a strong nonlinear association with glucose. Regression models are subsequently evaluated using four feature configurations. The temporal feature set produced the best glucose-bin-level estimation performance; at a 15 mg/dL bin width, linear regression achieved an *R*^2^ of 0.987, a mean absolute error of 3.98 mg/dL, a root-mean-square error of 4.58 mg/dL, and a mean absolute relative difference of 2.4% under leave-one-bin-out cross-validation. We note that the error of ∼5 mg/dL is well within (< 3 ×) the error margin of commercial glucometers (∼15 mg/dL). These findings suggest that breath-hold-evoked fNIRS not only captures interpretable hemodynamic characteristics but also provides a sound and sensitive basis for noninvasive glucose estimation.

## I Introduction

Diabetes has become one of the most pressing long-term health challenges worldwide. The International Diabetes Federation estimates that 589 million adults aged 20–79 years are living with diabetes, and projects this number to reach 853 million by 2050 [2]. For many individuals, glucose measurement is therefore not an occasional diagnostic procedure but a repeated part of everyday disease management. Finger-prick glucometers remain widely used because they are accessible and clinically familiar, yet repeated skin puncture causes pain, inconvenience, and a continuing burden of consumables [3]. Continuous glucose monitoring has improved temporal coverage, but it still relies on a sensor inserted beneath the skin [4], [5]. These limitations have sustained interest in development of painless, wearable alternatives, but reliable noninvasive glucose measurement remains an open problem.

Optical methods are among the most extensively investigated approaches as they provide information on absorption, scattering, blood volume, oxygenation, and tissue composition [6], [7]. Earlier studies used diffuse near-infrared spectroscopy and transmission or reflectance measurements at the fingertips to model glucose-related optical changes [8], [9]. Subsequent systems combined multi-wavelength near-infrared sensing with impedance measurements, custom-integrated circuits, embedded electronics, and signal-conditioning hardware [10]. More recent prototypes have explored reflective short-wave near-infrared sensing [8], portable electronic platforms [9], multi-wavelength calibration with machine learning [10], and integrated sensing and data-analytic frameworks [11]. However, they are limited by unique requirements such as requiring multiple modes of measurement, extensive computational resources, or suffering from low sensitivity. Clinical and translational efforts have also broadened the optical landscape through mid-infrared spectroscopy [12], polarization-based optical sensing [13], and photoplethysmography (PPG)-based approaches, as reviewed in a rapidly growing body of literature [13]. Collectively, these studies show that optical signals can contain glucose-related information, but they also expose the central difficulty of the field: glucose-dependent variations that lack an internal physiological reference are often subtle and are mixed with changes arising from tissue structure, skin properties, probe pressure, motion, temperature, perfusion, hydration, and inter-individual physiology, thereby making it hard to detect and measure reliably.

Machine learning has become central to noninvasive glucose research, but reported models share two weaknesses. First, most are built on PPG or on changes in the optical propagation of near-infrared signals [14]–[18], in which the glucose-related component is small and mixed with skin, perfusion, and motion effects. Second, their features are engineered or learned representations that are rarely tied to a physiological mechanism, and algorithm comparisons [19] show which model fits best but not why. High prediction accuracy alone therefore does not show that a model captures a glucose-related signal. What is needed is a set of interpretable features from a physiologically motivated signal. This is the approach we have taken here.

Simultaneously, a slew of related machine-learning work forecasts future glucose from earlier CGM records, insulin delivery, meals, and activity [20]–[27]. However, here we focus on estimating the amount of blood glucose from an independent physiological signal that is tied to functional near-infrared spectroscopy (fNIRS) changes. Such an approach offers a distinct perspective on this problem. Rather than targeting glucose absorption directly, we use fNIRS light to quantify relative changes in oxygenated hemoglobin (HbO) and deoxygenated hemoglobin (Hb) [28], [29] triggered by breath-holding activity and use the vasculature dynamics and its dependence on glucose, providing a portable measure of glucose estimates from cortical and superficial tissue hemodynamics. This indirect physiological route is plausible because glucose availability, cerebral metabolism, oxygen extraction, and vascular regulation are closely linked.

Magnetic resonance measurements have shown that acute glucose ingestion can alter cerebral oxygen metabolism and oxygen extraction even when global cerebral blood flow remains comparatively stable [30]. In a controlled fNIRS experiment, glucose ingestion and individual glucose-regulation capacity modulated prefrontal activation during dual task performance in fasting older adults [31]. Evidence from hypoglycemic clamp studies further shows that reduced glucose availability can alter task-evoked brain activation and suppress hemodynamic signal responses [32], [33]. These observations do not imply that fNIRS directly measures glucose concentration. They do, however, support the hypothesis that changes in glycemic state may be reflected indirectly in the magnitude, timing, and morphology of a hemodynamic response. Evidence on using fNIRS signals to probe the effect of diabetes on prefrontal activation patterns is emerging [34]. Beyond acute glucose variation, fNIRS studies have identified altered cortical activation or connectivity in young people with type 1 diabetes [35], in older adults with diabetic peripheral neuropathy during task performance [36], and in individuals with type 2 diabetes and mild cognitive impairment [37]. Although these studies address different populations and experimental questions, they collectively suggest that measurable changes in cortical hemodynamics accompany metabolic disease and glycemic physiology. Despite these indications, it remains unknown whether these properties can be used to quantitatively measure blood glucose. Here, we tested whether a regression algorithm trained on physiologically relevant features extracted from fNIRS short- and long-channel responses during a standardized vascular challenge can reliably estimate blood glucose.

Addressing this question requires careful separation of glucose-associated effects from systemic and extracerebral influences. fNIRS measurements are sensitive not only to cortical hemodynamics but also to scalp blood flow, respiration, arterial pressure, heart rate, autonomic activity, and motion. It has been described how these factors can generate false-positive or false-negative interpretations in fNIRS studies [38]. It is further demonstrated that task-evoked sympathetic changes can produce substantial extracerebral hemodynamic artifacts, particularly in prefrontal HbO recordings [39]. These concerns are especially relevant to glucose studies because meal timing, insulin release, autonomic state, and vascular tone may change together. A robust analysis should therefore treat HbO and Hb together, apply explicit signal quality control and artifact reduction, standardize the experimental task, and interpret associations as glucose-related rather than automatically causal.

Voluntary breath-holding provides a practical way to elicit a structured hemodynamic response. The rise in carbon dioxide associated with breath-holding drives cerebrovascular reactivity and produces characteristic changes in HbO and Hb that can be measured with fNIRS [40]. Breath-hold fNIRS responses have been investigated as markers of cerebrovascular function [41]. Importantly, Breath-hold amplitude, along with baseline characteristics, response magnitude, timing, waveform shape, recovery pattern, variability, frequency content, signal quality, and response asymmetry, provide vital information about the underlying vascular and metabolic response. If glucose levels modulate oxygen utilization, vascular tone, systemic physiology, or cerebrovascular reactivity, these response features may more clearly reveal that modulation. The breath-hold paradigm, therefore, serves as a controlled physiological probe independent of variations arising from skin and other physical characteristics.

## II Materials and Methods

### II-A Participants and Protocol

Thirty healthy participants (with no known history of diabetes) took part in this study, including 9 females and 21 males, aged 24–30 years. Out of these 30 participants, 5 of them participated in more than one data collection session, while the remaining 25 contributed only once. In total, this provided 52 glucose measurement sessions, as shown in Fig. 1A. Sessions were assigned to 14 predefined meal-timing groups to capture variation both before and after food intake. Group G0 was recorded 30 min before a meal, G1 was recorded 20 min after the meal, G2–G12 followed at 20 min intervals, and G13 was recorded 80 min after G12. The timing and number of participants in each group are shown in Fig. 1A. All participants received an explanation of the procedure and provided written informed consent. The study was approved by the Institute Human Ethics Committee (IHEC) of the Indian Institute of Science (IISc), Bengaluru.

**Figure 1:**
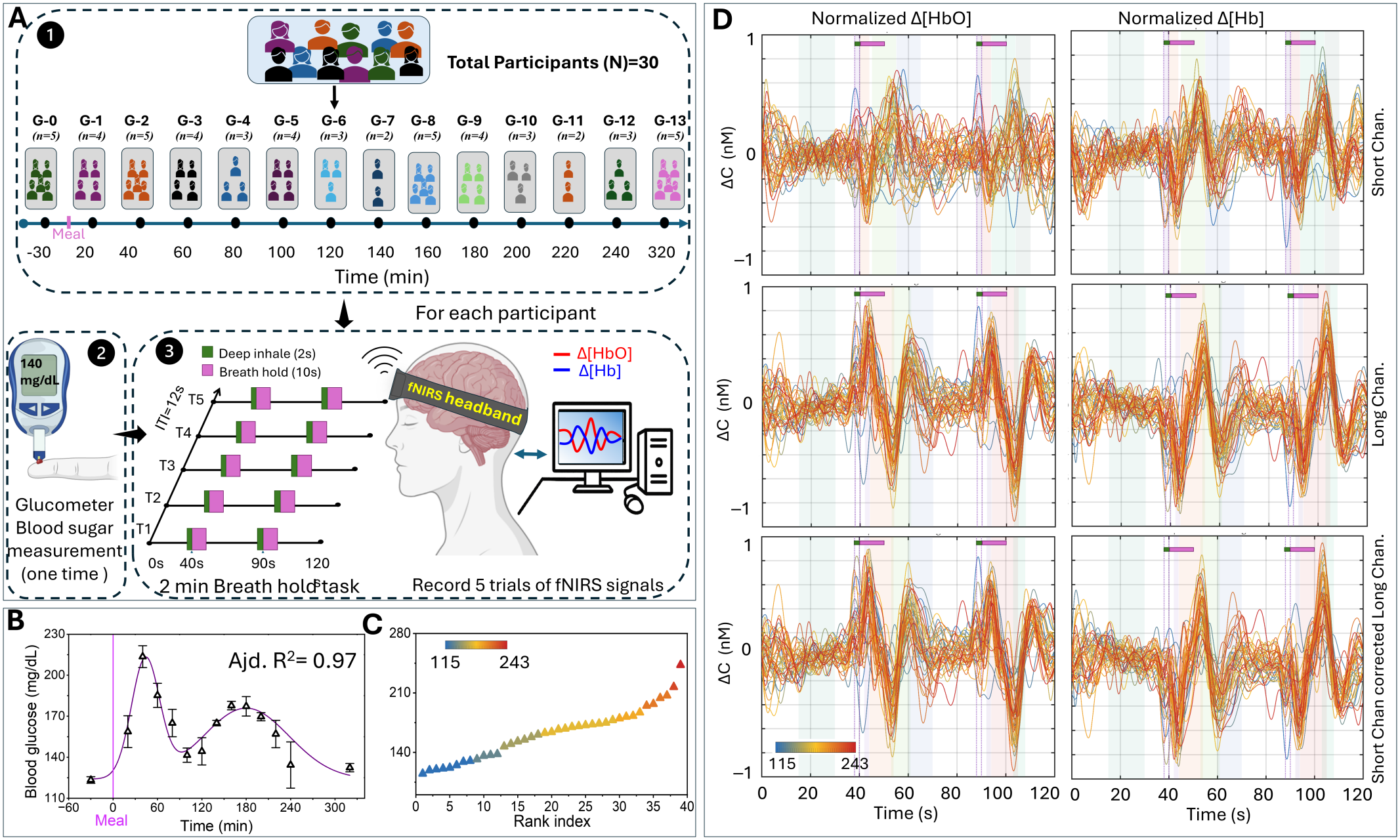
Experimental protocol, reference glucose measurements, and prefrontal fNIRS responses. (A) Participants were assigned to 14 groups (G0 to G13) according to the time elapsed since their last meal. Thirty participants (9 female and 21 male) contributed 52 measurement sessions, as some participated on multiple occasions. Blood glucose was measured using an Accu-Chek glucometer immediately before fNIRS recording. Five 2-min fNIRS trials were acquired during a voluntary breath-hold task with a 12-s inter-stimulus interval. (B) Mean blood glucose for each meal timing group, presented as mean *±* SEM. The temporal profile was fitted using a bi-Gaussian function (adjusted *R*^2^ = 0.97). (C) The 39 unique glucose values obtained from the 52 measurement sessions are arranged in ascending order. (D) Normalized changes in Δ[HbO] and Δ[Hb] from the short, long, and short-channel-corrected long channels. Colors indicate increasing glucose concentration from blue to red. Deep inhalation and breath-hold periods are marked by green and magenta bars, respectively.

### II-B fNIRS Acquisition

We used a custom wearable functional near-infrared spectroscopy (fNIRS) system that we previously developed and reported in [1]. The device was positioned over the prefrontal cortex in Brodmann area 10. The device recorded changes in oxygenated hemoglobin (HbO) and deoxygenated hemoglobin (Hb) using short- and long-separation channels. The fNIRS device used 740 nm and 850 nm LEDs and silicon photodiodes as detectors. Source-detector separation distances are 1 cm and 3 cm (short and long channels, respectively), with a sampling frequency of 10 Hz. The concentration change calculation from raw acquired data is as described in [1]. Reference blood glucose was measured (in mg/dL) with an Accu-Chek Active glucometer (Roche Diabetes Care India Pvt. Ltd.) just before the start of fNIRS recording.

Each trial lasted 2 min, with a voluntary deep inhalation (2 s) before each breath-hold (10 s). Subjects were guided by an auditory cue (a beep) to take a deep inhale, followed by a breath hold. Two breath-hold events were included to examine the repeatability of the response. Five fNIRS trials were recorded with an ITI of 12 s for each glucose measurement session, yielding 260 files in total. Every trial remained linked to its original glucose value throughout processing.

### II-C Signal Processing

Signal processing was performed in MATLAB 2025b. Each trace was smoothed using a moving average with a 15-sample half-window, filtered with a fifth-order zero-phase Butterworth bandpass filter from 0.01 to 0.25 Hz. Trials with a root mean square amplitude more than three standard deviations from the corresponding distribution were rejected [42]. Thus, 247 good and 13 bad trials were obtained. Repeated glucose values were pooled only when summaries were generated for the same measured concentration.

To reduce the contribution of superficial hemodynamic fluctuations to the long-separation fNIRS measurements, short-channel regression was performed separately for each accepted trial and chromophore. The short-separation signal was used as a regressor to estimate the superficial component present in the long-separation signal. The corrected long-channel response was obtained as:

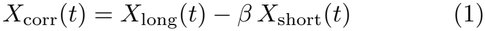

where *X*_long_(*t*), *X*_short_(*t*) and *X*_corr_(*t*) denote the long-separation, short-separation, and corrected long-separation hemoglobin concentration signals, respectively, and *β* is the baseline regression coefficient as estimated:

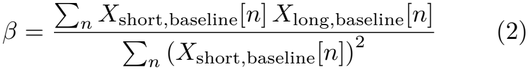

Thus, the two physical channels (1 cm and 3 cm separations) yielded three signal configurations: short, long, and corrected long, the last obtained by regressing the short-channel signal from the long-channel signal (Eqs. (1)–(2)).

### II-D Hemodynamic Feature Extraction

The signal was divided into baseline, deep inhalation, breath hold, overshoot, and recovery phases. Separate windows were used for the short and long channels because we noticed that their response timing differed (Table 1). Features were extracted from accepted trials for HbO, Hb, and HbT. The analysis describes temporal, morphological, statistical, spectral, and spatial characteristics. These included baseline mean, variability, and drift; breath-hold peak, mean, area under the curve, rise time, and latency; overshoot and recovery slopes; recovery time constant; breath hold asymmetry and area ratio; root mean square amplitude, skewness, and kurtosis; signal-to-noise ratio; spectral entropy, dominant frequency, and band power; and moving average-based signal indices. Additional descriptors included the coefficient of variation, breath-hold index, response sensitivity, signal roughness, high-frequency power, phase-specific slopes, and Hjorth complexity. Descriptions of these features are provided in Supplementary Table S1. Signal roughness, high-frequency power ratio, spectral entropy, Hjorth mobility and complexity, and CV were computed on the baseline segment. The high-frequency power ratio (power at *f ≥* 0.25 Hz relative to total Welch power, up to the 5 Hz Nyquist frequency) was computed on the unfiltered signal, before moving-average smoothing and band-pass filtering (Supplementary Table S2).

**Table 1:** Channel-specific feature-extraction window.

| **Phase** | **Short channel (s)** | **Long and corrected long (s)** | **Purpose** |
|---|---|---|---|
| Baseline 1 | 15–30 | 15–30 | Normalization and resting variability |
| Deep inhalation 1 | 38–40 | 42–44 | Preceding inhalation |
| Breath hold 1 | 40–44 | 44–54 | First vascular challenge |
| Overshoot 1 | 45–55 | 54–61 | Post-hold peak response |
| Recovery 1 | 55–65 | 60–70 | Return towards baseline |
| Deep inhalation 2 | 88–90 | 92–94 | Preceding inhalation |
| Breath hold 2 | 90–94 | 94–104 | Second vascular challenge |
| Overshoot 2 | 94–104 | 104–108 | Second post-hold response |
| Recovery 2 | 104–110 | 108–120 | Late recovery |

The temporal characteristics of the breath-hold-evoked hemodynamic response were quantified using phase-specific features extracted from the predefined analysis windows. In particular, baseline drift, breath-hold rise and fall slopes, overshoot decay slopes, recovery slopes, and inter-breath-hold slopes were calculated to characterize the direction and rate of changes in hemoglobin concentration. For a given analysis window ℰ, the temporal slope was determined using ordinary least-squares regression as:

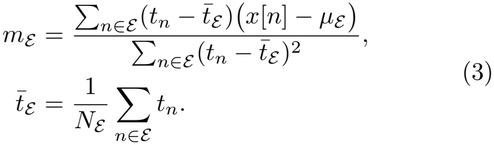

where *t*_*n*_ and *x*[*n*] represent the sampling time and corresponding baseline-corrected hemoglobin concentration at sample *n*, respectively. The terms 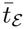 and *µ*_ℰ_ denote the mean sampling time and mean hemoglobin concentration within epoch *ε*, respectively, while *N*_ℰ_ represents the number of samples in that epoch. The same mathematical operation was applied to different physiological phases using the channel-specific analysis epochs defined in Table 1. These slope-based descriptors were used to characterize the temporal evolution of the breath-hold-evoked hemodynamic response and to investigate its association with reference blood glucose concentrations.

### II-E Modified breath-hold index (mBH index)

A modified breath-hold index was defined as

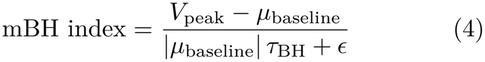

where *V*_peak_ denotes the peak value of the hemodynamic response, *µ*_baseline_ is the mean signal during the baseline period, and *τ*_BH_ is the breath-hold duration *ϵ* is a small value (defined as in MATLAB) to handle cases where the denominator is zero. This formulation was adapted from the conventional breath-holding index used in cerebrovascular reactivity assessment, with the fNIRS-derived hemodynamic response replacing cerebral blood-flow velocity [43], [44].

### II-F Response sensitivity

The sensitivity of the measured hemodynamic response to the breath-hold challenge was additionally quantified relative to baseline signal variability. This measure was intended to distinguish changes in the evoked response from fluctuations present during the resting baseline. This response sensitivity metric was adopted from [1] and is given as:

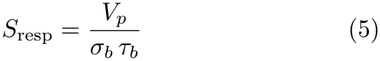

where *V*_*p*_ is the normalized peak value of the breath-hold response, *σ*_*b*_ standard deviation of baseline, and *τ*_*b*_ is the baseline duration. Sensitivity was evaluated separately for the breath-hold events and channel configurations. The resulting measures were examined for their association with reference glucose concentration.

### II-G Statistical analysis

Feature values were examined against the glucometer-measured glucose concentration. Group differences were assessed using one-way analysis of variance and the Kruskal-Wallis test. Effect sizes were reported with the corresponding significance tests. Pearson correlation was used to assess approximately linear relationships, while Spearman correlation was used to assess monotonic trends and non-normal features. Statistical significance was set at *p <* 0.05.

### II-H Glucose Estimation and Validation

#### 1 Methodological and Validation Considerations

Because finger-prick glucometers exhibit an inherent measurement uncertainty of *±*15 mg/dL and single-trial fNIRS recordings contain physiological breath-to-breath variability, regression analyses were formulated at the glucose-bin level rather than the unaggregated single-trial level. Aggregating feature vectors within fixed concentration intervals attenuates random trial-level and reference-meter noise, allowing evaluation of whether the extracted hemodynamic descriptors track systematic shifts across the glycemic spectrum. Accordingly, the leave-one-glucose-bin-out results are interpreted as a proof-of-concept demonstration of group-level glycemic sensitivity rather than subject-independent clinical prediction.

#### 2 Feature representation and regression

To investigate whether the extracted hemodynamic characteristics could support blood glucose estimation, a feature-based regression framework was implemented. For each observation, the extracted temporal, morphological, statistical, spectral, and complexity descriptors were organized into a feature vector. The relationship between the fNIRS-derived feature representation and the reference glucose concentration was modeled as

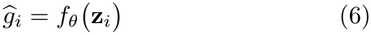

where **z**_*i*_ denotes the extracted feature vector, *f*_*θ*_ represents the regression model parameterized by *θ*, and *ĝ*_*i*_ denotes the estimated glucose concentration. Four feature configurations were evaluated: (i) significantly correlated features, (ii) temporal features, (iii) combined significantly correlated and temporal features, and (iv) all extracted features. Multiple regression algorithms were compared to examine the predictive information captured by these different representations.

#### 3 Glucose-bin aggregation

For exploratory glucose-bin-level estimation, the reference glucose concentrations were partitioned into intervals with bin widths (*w*) ranging from 2 to 18 mg/dL. The lower boundary of the binning range (*e*_min_) was determined from the minimum observed glucose concentration (*g*_min_), as defined in Eq. (7). Each observation was assigned to its corresponding glucose bin, and the feature vectors and reference glucose values within each nonempty bin were averaged to obtain a representative observation. The mean feature vector and reference glucose concentration for bin *b* were calculated as

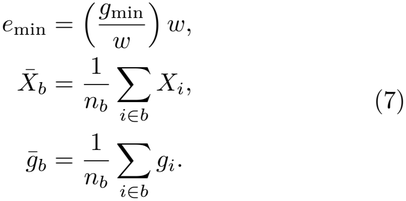

where *X*_*i*_ denotes the feature vector of observation *i, g*_*i*_ represents its corresponding reference glucose concentration, and *n*_*b*_ is the number of observations assigned to bin *b*. The quantities 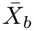 and 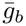 denote the mean feature vector and mean reference glucose concentration of that bin, respectively. Regression models were evaluated using leave-one-glucose-bin-out cross-validation, in which one aggregated bin was excluded from model training during each iteration and subsequently used for testing. Missing-value imputation, feature scaling, and polynomial transformations, where applicable, were fitted using only the training data within each cross-validation fold.

### II-I Performance and agreement analysis

Performance was evaluated using coefficient of determination (*R*^2^), mean absolute error (MAE), root mean square error (RMSE), mean absolute relative difference (MARD), and Pearson correlation. Diagnostic analysis included plots of reference versus estimated glucose, residuals versus estimated glucose, a normal Quantile-Quantile (Q-Q) plot, and Bland-Altman analysis with mean bias and 95% limits of agreement.

## III Results

### III-A Experimental Responses

Thirty participants contributed to 52 measurement sessions (a few participants (*n* = 5) gave their data before and after meals) on different occasions. These sessions produced 39 unique glucose values ranging from 115 to 243 mg/dL, where *±*15 mg/dL is the limit of the detection sensitivity of the glucometer. The mean glucose concentration changed markedly with time after the last meal and followed a bimodal profile with an adjusted R-squared of 0.97 (Fig. 1B). The breath-hold task produced reproducible changes in HbO, Hb, and HbT in the short, long, and corrected long channels. The hemodynamic response during breath-hold events showed distinct profiles between channels (Fig. 1D). The magnitude and temporal pattern of these responses varied across the measured glucose range. While the short channel exhibited an immediate but transient response, the long channel displayed a response with a delayed onset (by 4–5 seconds) but a dynamic that sustained the entire 10-second event duration individual glucose-level traces and heatmaps are provided in Supplementary Fig. S1.

### III-B Glucose-Feature Associations

Next, we identified several fNIRS features (Supplementary Table S1) that were significantly associated with glucose concentration using Pearson and Spearman analyses Fig. 2. Significant positive and negative relationships were observed among features describing the baseline, breath hold, overshoot, recovery, spectral behavior, and signal smoothness. The direction and strength of these associations differed across HbO and Hb, as well as among the three channel configurations short, long, and short-channel-corrected long). Many features are found to be significantly correlated in Pearson and Spearman; few are significant only in the Spearman analysis, indicating that some relationships were monotonic but not strictly linear.

**Figure 2:**
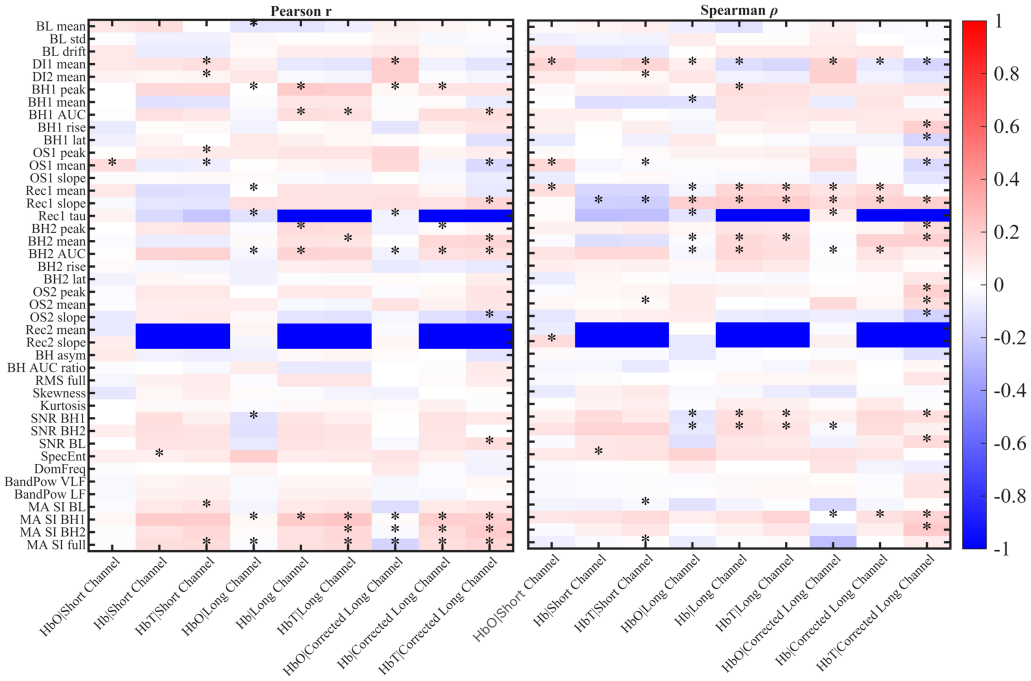
Correlation analysis of fNIRS signal features. Pearson *r* and Spearman *ρ* correlations between blood glucose and the extracted features across HbO, Hb, and HbT signals from the short, long, and corrected long channels. Asterisks indicate *p <* 0.05.

The row-standardized feature maps further show distinct patterns across glucose levels, hemodynamic signals (HbO, Hb, and HbT), and channels (Supplementary Fig. S2).

### III-C Temporal characteristics of the fNIRS response

The temporal profiles of the hemodynamic signals showed clear variations across glucose levels (Fig. 1D). Therefore, we focused on temporal features extracted from these signals and investigated their glucose-dependent trends. The ANOVA, effect-size, and correlation analyses showed that several temporal features differed significantly across glucose levels (Fig. 3A). These included breath-hold rise and fall slopes, overshoot decay slopes, peak latency, channel lag, breath-hold AUC asymmetry, baseline slope, and the inter-breath-hold slope (definitions are provided in Supplementary Table S1). However, statistical significance did not always correspond to a strong monotonic relationship with glucose, highlighting the complementary roles of ANOVA, *η*^2^, and Spearman correlation (Fig. 3B, C).

**Figure 3:**
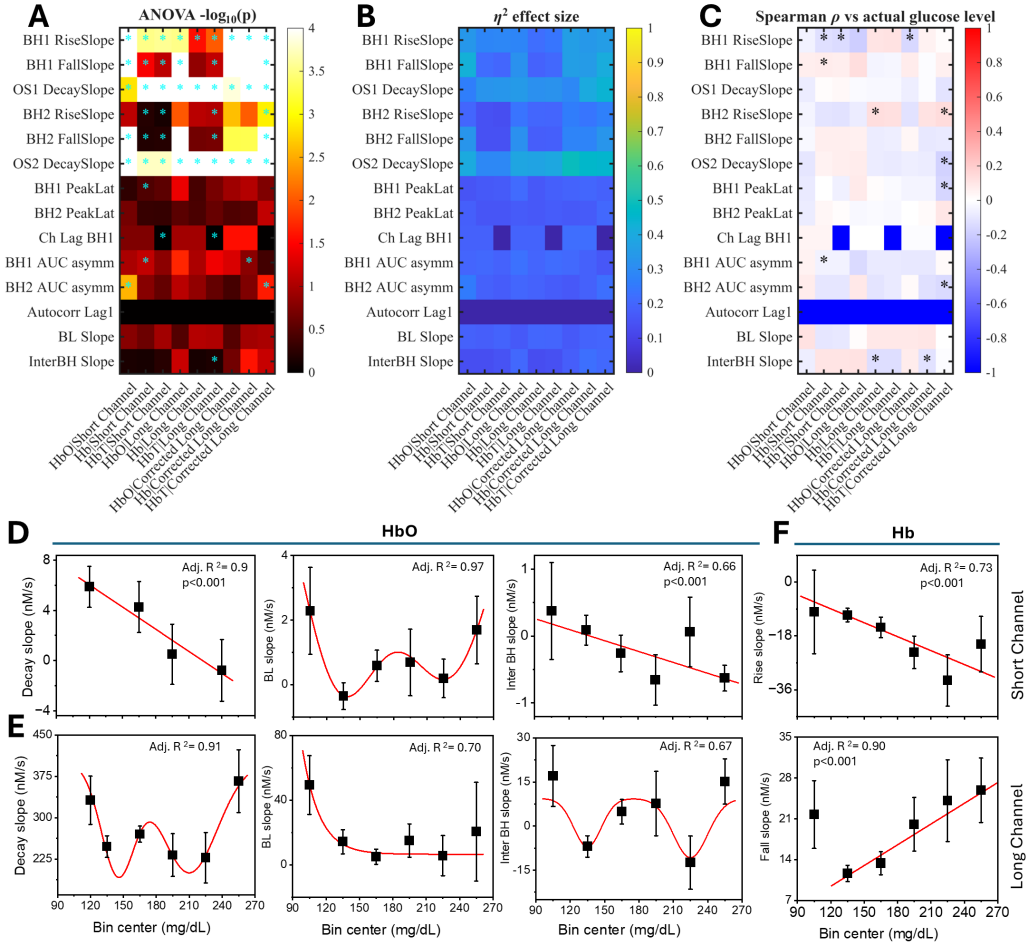
Statistical assessment of temporal fNIRS features and their glucose-dependent trends. (A) ANOVA significance expressed as − log_10_(*p*), identifying features that differ across glucose levels. (B) corresponding *η*^2^ effect sizes. (C) Spearman correlation, *ρ*, between each feature and measured glucose. Columns represent HbO, Hb, and HbT signals from the short, long, and corrected long channels. Asterisks indicate *p <* 0.05. (D, E) HbO decay, baseline, and inter-breath-hold slopes for the short and long channels, respectively. (F) Hb rise and fall slopes in the short channel. Red curves show the fitted glucose-dependent trends. Adjusted *R*^2^ and *p*-values are reported where applicable.

We fit the variation of these selected features as a function of blood glucose using (line, exp, or Gaussian). The best fit is determined using the chi-square (*χ*^2^) test. The fitted temporal trends are shown in Fig. 3 (D–F). In the short-channel HbO signal, the decay slope decreased with increasing glucose (adjusted *R*^2^ = 0.90, *p <* 0.001), while the baseline slope followed a nonlinear relationship (adjusted *R*^2^ = 0.97). The inter-breath-hold slope also decreased with glucose (adjusted *R*^2^ = 0.66, *p <* 0.001). Similar glucose-associated trends were observed in the long channel, with adjusted *R*^2^ values of 0.91, 0.70, and 0.67 for the decay, baseline, and inter-breath-hold slopes, respectively. For short-channel Hb, the rise slope became more negative with increasing glucose (adjusted *R*^2^ = 0.73, *p <* 0.001), whereas the fall slope increased (adjusted *R*^2^ = 0.90, *p <* 0.001).

Additional analysis shows that signal roughness, the mean absolute second difference of the baseline-segment signal, quantifies sample-to-sample irregularity (Supplementary Table S2) and displays nonlinear relationships with glucose in both the short and long channels (Supplementary Fig. S4E and F). For most signals, roughness increased towards intermediate glucose levels and decreased at higher concentrations. Hjorth mobility showed stronger glucose-associated behavior (Supplementary Fig. S4G and H). Short-channel Hb mobility increased with glucose (*R*^2^ = 0.87, Adj. *R*^2^ = 0.84, *p <* 0.001), while HbT mobility followed a nonlinear (Gaussian) trend (*R*^2^ = 0.94, Adj. *R*^2^ = 0.82). In the long channel, mobility follows a nonlinear (Gaussian) trend, and the fits produced *R*^2^ values of 0.95, 0.90, and 0.95 for HbO, Hb, and HbT, respectively. Hjorth complexity (Supplementary Fig. S4I and J) was particularly informative in the short channel. HbO complexity followed a nonlinear relationship with glucose and yields an adjusted *R*^2^ of 0.997 when fit with a Gaussian function, whereas Hb complexity decreased with glucose and has an adjusted *R*^2^ of 0.98 (*p <* 0.001). The corresponding long-channel complexity measures show less systematic variation.

High-frequency (*>* 0.25 Hz, calculated before applying a bandpass filter with 0.01 to 0.25 Hz) power and spectral entropy showed clear glucose-associated patterns (Supplementary Fig. S4A and B and Supplementary Fig. S4C and D). In the long channel, high-frequency power followed nonlinear trends, particularly for Hb and HbT, with adjusted *R*^2^ values of 0.64 and 0.67, respectively. The fit responses generally reach their highest values in the intermediate glucose range. Spectral entropy shows even stronger relationships. In the short channel, HbO spectral entropy followed a nonlinear trend (*R*^2^ = 0.92, adjusted *R*^2^ = 0.85), while Hb spectral entropy increased with glucose (*R*^2^ = 0.95, adjusted *R*^2^ = 0.90, *p <* 0.001). The corresponding HbT relationship was weaker (*R*^2^ = 0.633, adjusted *R*^2^ = 0.39). In the long channel, adjusted *R*^2^ values of 0.88, 0.63, and 0.80 were obtained for HbO, Hb, and HbT, respectively.

Furthermore, we observed that within-breath-hold AUC asymmetry changed with glucose concentration (Supplementary Fig. S3). Within-breath-hold AUC asymmetry was computed for each breath hold by splitting the channel-specific window (Table 1) at its midpoint and taking the magnitude of the net area. The index is (AUC_1st_ *−* AUC_2nd_)*/*(AUC_1st_ + AUC_2nd_), dimensionless, between *−*1 and +1. Positive values indicate an early-weighted response and negative values a late-weighted one. The long-channel asymmetry measures generally exhibited exponential decay, whereas the short-channel relationships varied among HbO, Hb, and HbT. The correlation between the short- and long-channel responses increased significantly with glucose, with adjusted *R*^2^ values of 0.97, 0.93, and 0.71 for HbO, Hb, and HbT, respectively (*p <* 0.001).

### III-D Physiological Indices

The features identified in Section II-D are associated with the dynamics of how our vasculature responds to dilation and contraction signals. We reasoned that the extent of dilation and contraction triggered by hypoxia induced by breath-holding could itself be a physiological readout that is sensitive to glucose. We investigated glucose-dependent variation in the sensitivity (def. in SI Table S2) of the hemodynamic response to the breath-hold challenge. Response sensitivity saturates with an increase in glucose value in the long channel (Fig. 4A, right), while this pattern is not observed in the short channel for both the first and second breath-hold periods and across HbO, Hb, and HbT (Fig. 4A, left). Further, the coefficient of variation (CV) of the fNIRS signals showed a nonlinear (Gaussian) association with glucose (Supplementary Fig. S5).

**Figure 4:**
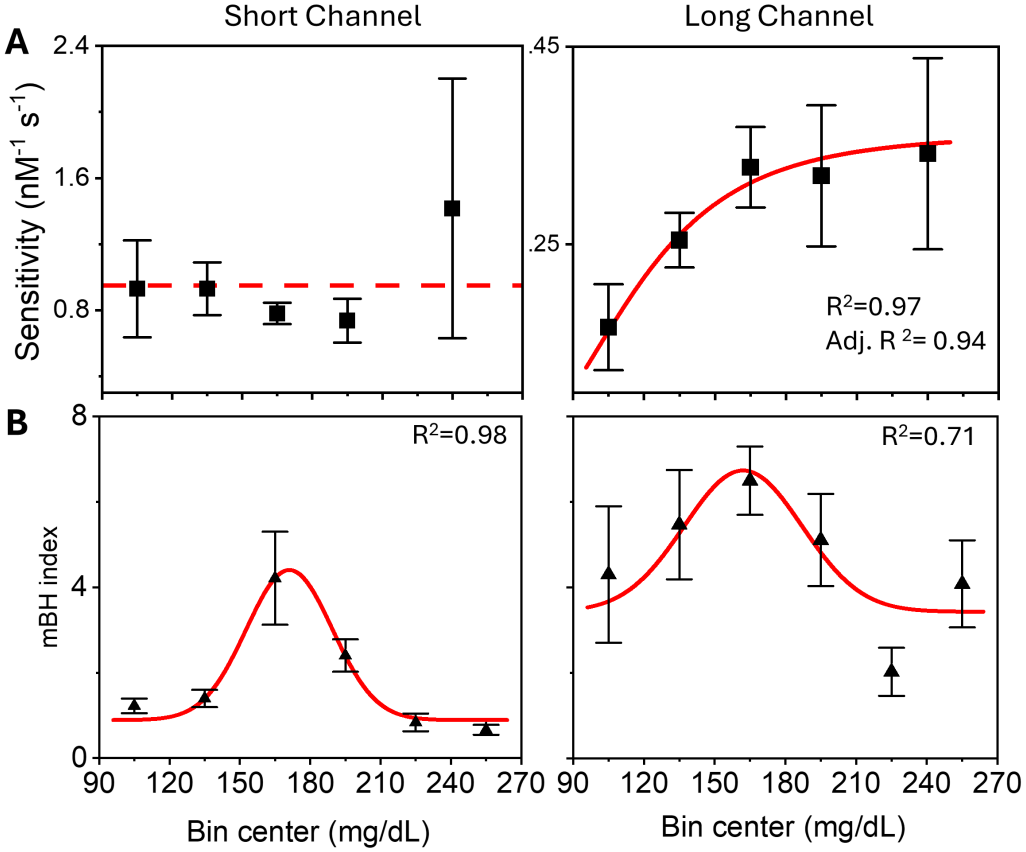
(A) Response sensitivity of fNIRS signals and Glucose-associated modified breath-hold index. Response sensitivity for HbT during the breath-hold periods was defined as the normalized peak divided by the product of baseline standard deviation and baseline duration. Red curves show the fitted glucose-dependent trends. Dashed red lines indicate the corresponding mean level. Model *R*^2^, adjusted *R*^2^, and significance values are shown where applicable. (B) Modified breath-hold index for HbT in the short (left) and long channel (right).

We further examined whether the glucose level was associated with the modified breath-hold index (mBH index), defined in Eq. (4). The conventional breath-holding index is commonly used as a measure of cerebrovascular reactivity and is based on the relative change in cerebral blood-flow velocity induced by breath-holding, normalized by the duration of the breath-hold stimulus [43], [44]. In the present study, this concept was adapted to the fNIRS response by normalizing the peak breath-hold-evoked signal change relative to the baseline mean and breath-hold duration. The resulting BH index therefore provides a normalized measure of the magnitude of the breath-hold-evoked hemodynamic response. The mBH index peaks at around 170 mg/dL in both short and long channels (Fig. 4B).

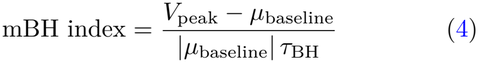

where, *V*_peak_ = peak value, *µ*_baseline_ = Baseline mean, *τ*_BH_ = Breath-hold duration.

Also, the coefficient of variation (CV) of long-channel HbT and the modified breath-hold index varied across glucose levels (Fig. 4B).

### III-E Glucose Estimation

Having characterized the identified features and examined their dependence on glucose level, we next evaluated the regression performance for a choice of methods. We reasoned that if we are able to identify features whose values rely on blood glucose, then identifying a subset could help us train a regression algorithm that would predict the blood glucose values from these measurements. We tested this using four feature configurations: (i) significantly correlated features set: base features (Table S1) with Pearson or Spearman *p <* 0.05 for a given channel and chromophore; (ii) temporal features alone; (iii) the combination of significantly correlated and temporal features; and (iv) the complete feature set including both significant and non-significant features.

Our comparison showed that the temporal feature set produced the strongest performance (Fig. 5). At a glucose bin width of 15 mg/dL, linear regression achieved a leave-one-out *R*^2^ of 0.987, an MAE of 3.98 mg/dL, an RMSE of 4.58 mg/dL, and a MARD of 2.4%. Estimated glucose values closely followed the identity line, and the residuals showed only a weak trend across the estimated range. Bland-Altman analysis yielded a mean estimate minus reference bias of approximately *−*1.38 mg/dL, with 95% limits of agreement from *−*10.47 to 7.71 mg/dL.

**Figure 5:**
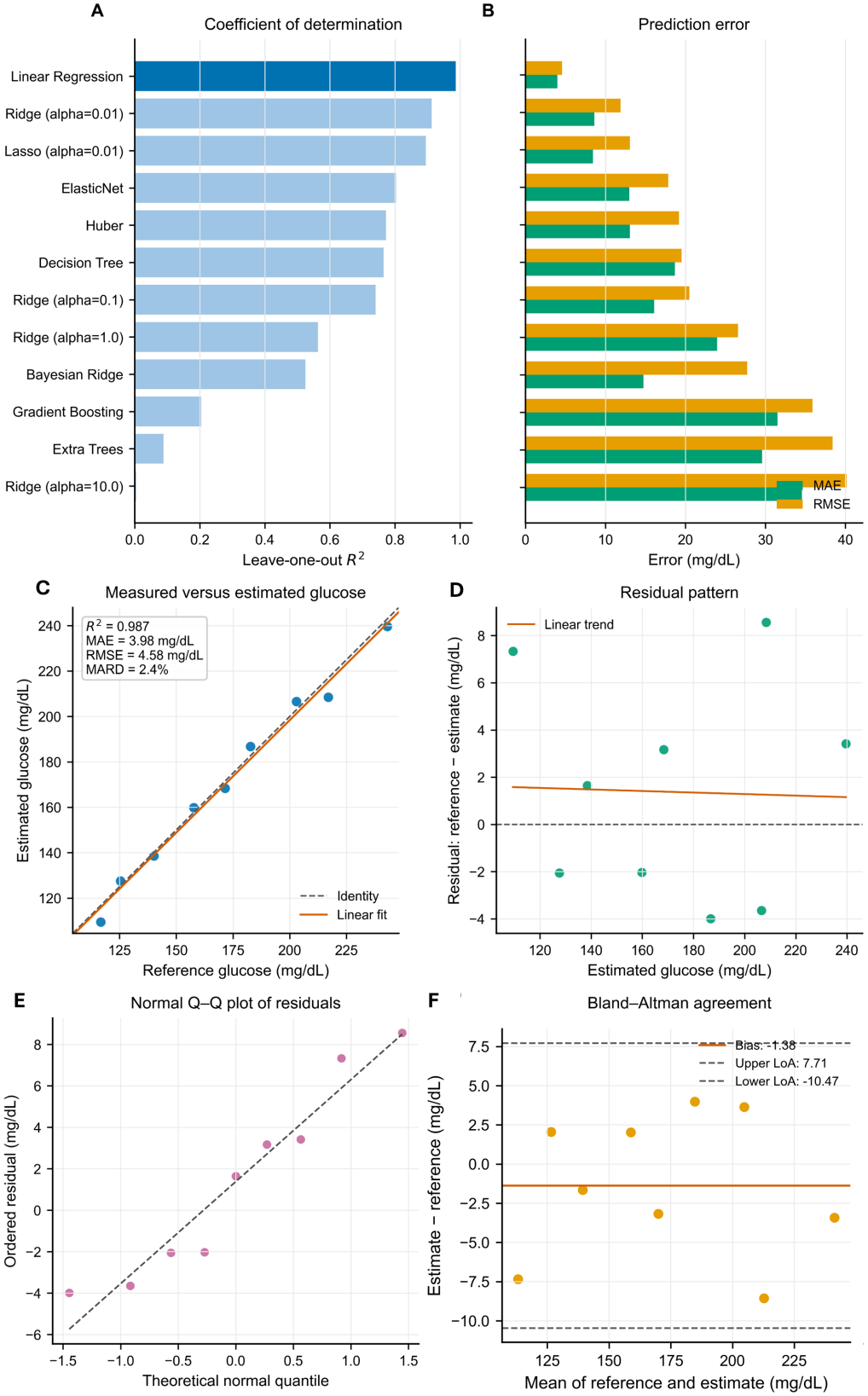
Regression model comparison and prediction diagnostics using temporal features. Results are shown for a glucose bin width of 15 mg/dL under leave-one-out cross-validation. (A) Coefficient of determination for the evaluated regression models, with the selected linear regression model highlighted. (B) Corresponding mean absolute error (MAE) and root mean squared error (RMSE). (C) Reference versus estimated glucose-bin values with identity and fitted regression lines. (D) Residuals plotted against estimated glucose. (E) Normal Q-Q plot of the residuals. (F) Bland-Altman analysis showing the mean bias and 95% limits of agreement. The selected model achieved *R*^2^ = 0.987, MAE = 3.98 mg/dL, RMSE = 4.58 mg/dL, and MARD = 2.4%.

Using only the significantly correlated features, the Extra Trees model achieved *R*^2^ = 0.608, MAE = 21.06 mg/dL, RMSE = 23.53 mg/dL, and MARD = 12.4% at the selected glucose bin width of 11 mg/dL (Table 2). The Bland-Altman analysis showed a negligible mean bias of 0.01 mg/dL, although the 95% limits of agreement are relatively wide, ranging from *−*48.37 to 48.39 mg/dL.

**Table 2:** Comparison of blood glucose estimation performance across different fNIRS feature configurations.

| **Feature configuration** | **Best regression model** | **Bin width (mg/dL)** | *R*<sup>2</sup> | **MAE (mg/dL)** | **RMSE (mg/dL)** | **MARD (%)** |
|---|---|---|---|---|---|---|
| Significantly correlated features | Extra Trees | 11 | 0.608 | 21.06 | 23.53 | 12.4 |
| Temporal-only features | Linear Regression | 15 | 0.987 | 3.98 | 4.58 | 2.4 |
| Significantly correlated + temporal features | Lasso | 9 | 0.714 | 17.28 | 20.02 | 11.0 |
| All extracted features | Lasso | 7 | 0.738 | 13.07 | 18.63 | 7.5 |

Combining the significantly correlated and temporal features improved performance relative to the significantly correlated set alone but remained below that of the temporal features. Lasso regression achieved *R*^2^ = 0.714, MAE = 17.28 mg/dL, RMSE = 20.02 mg/dL, and MARD = 11.0% at 9 mg/dL (Table 2). The corresponding mean bias was *−*3.06 mg/dL, with limits of agreement from *−*43.30 to 37.18 mg/dL.

Using the complete feature set, including both significant and non-significant features, Lasso regression achieved *R*^2^ = 0.738, MAE = 13.07 mg/dL, RMSE = 18.63 mg/dL, and MARD = 7.5% at a glucose bin width of 7 mg/dL (Table 2). This performance was better than that obtained using only the significantly correlated features or the combined set of correlated and temporal features, but remained below that of the temporal-only model.

The bin-width sensitivity analysis showed that regression performance depended on the degree of glucose aggregation (Supplementary Fig. S6). The selected bin widths were 11 mg/dL for the significantly correlated feature set, 15 mg/dL for the temporal feature set, 9 mg/dL for the combined feature set, and 7 for the complete feature set. Among these configurations, temporal descriptors of the breath-hold response yielded the most accurate glucose estimates.

## IV Discussion

We examined whether prefrontal cortex fNIRS responses evoked by voluntary breath-holding contain measurable information about blood glucose. This approach is different: breath-holding increases arterial carbon dioxide and produces a transient vasodilatory response [45]–[47]. The resulting changes in cerebral blood flow can be observed through HbO and Hb dynamics. The glucose-associated variations found in the current study may therefore reflect differences in cerebrovascular responsiveness. We believe that this distinction is important. The fNIRS signal is used as an indirect physiological marker, with its temporal behavior associated with the contemporaneous glucose value.

Across 52 measurement sessions, the glucose values ranged from 115 to 243 mg/dL. The glucometer-measured postprandial glucose response follows a biphasic dynamic and produced clear variations in the HbO, Hb, and HbT responses in cortical and non-cortical regions differentiated by short and long channels (Fig. 1). The results indicate that blood glucose level influences the hemodynamics as measured using fNIRS. The influence is not only reflected in the response amplitude but also influences the temporal, spectral, morphological, and complexity characteristics of the hemodynamic response. Breath-hold-evoked hemodynamic responses differed markedly between superficial and deeper brain regions. Short-separation channels corresponding to superficial regions showed responses distinct from those of long-separation channels. This temporal dissociation likely reflects distinct extracerebral and cerebral vascular dynamics that short channels predominantly capture, whereas longer separations are more sensitive to cortical responses [48]. During breath-holding, rising CO_2_ levels drive cerebral vasodilation and increase CBF, while ongoing tissue oxygen extraction contributes to the sustained HbO and Hb changes observed in deeper channels [49].

Several extracted features showed significant Pearson or Spearman associations with glucose level (Fig. 2), with the direction and strength of these relationships varying across features, chromophores (HbO, Hb, and HbT), and channel types. Such feature-dependent behavior is physiologically plausible, as acute changes in glucose availability can influence cerebral perfusion, oxygenation, and oxidative metabolism [30], [50] While long-separation channels capture most of the cerebral perfusion changes, the short-separation channels predominantly capture superficial systemic hemodynamic fluctuations, and both together can be used [48], [51].

We found the temporal characteristics of the breath-hold response are particularly informative, with rise slope, fall slope, decay slope, baseline slope, inter-breath-hold slope, peak latency, and AUC asymmetry varying across glucose levels (Fig. 3). While some features exhibited approximately linear associations, others showed nonlinear, including optimum or exponential, trends, indicating that glucose-related modulation of the hemodynamic response is not necessarily proportional across the measured glucose range. Such behavior may reflect the complex interplay between glucose-dependent cerebral metabolism, vascular reactivity, oxygen delivery, and neurovascular coupling, in which cerebral blood flow is dynamically matched to local metabolic requirements [52].

Differences were also observed between the first and second breath-hold responses, with response sensitivity, AUC asymmetry, and several phase-specific features varying between BH1 and BH2. Such inter-breath-hold differences may reflect physiological adaptation, incomplete recovery, or altered cerebrovascular and oxygenation dynamics during repeated breath-hold challenges. Repeated breath-hold studies have similarly reported changes in cerebral oxygenation and in the magnitude of hemodynamic response across successive trials [47], [53]. Thus, inclusion of two breath-hold events provided complementary information that would not have been captured from a single response alone.

The spectral and complexity analyses further supported the temporal findings. High-frequency power, spectral entropy, roughness, Hjorth mobility, and Hjorth complexity varied with glucose concentration, with several measures exhibiting stronger nonlinear trends than conventional amplitude-based features. Spectral entropy characterizes how signal power is distributed across frequencies, while Hjorth mobility and complexity quantify aspects of signal frequency content and temporal irregularity [54], [55]. The high fitted values observed for selected signal-channel combinations therefore suggest that glucose-associated information may be reflected not only in response magnitude but also in the spectral organization and dynamical complexity of the fNIRS signal.

Thus, we observe that blood glucose levels are associated with hemodynamics, as characterized by the defined features of the fNIRS-measured response signal. This influence on the fNIRS signal is sufficient to predict the blood glucose level. Using the temporal feature set, linear regression achieved a leave-one-out *R*^2^ of 0.987, an MAE of 3.98 mg/dL, an RMSE of 4.58 mg/dL, and a MARD of 2.4% at a glucose bin width of 15 mg/dL. The measured and estimated values were closely aligned, and the Bland-Altman analysis showed a small mean bias with comparatively narrow limits of agreement.

In contrast, models that used only significantly correlated features achieved lower accuracy. Combining the correlated and temporal features improved performance over the correlated feature set alone but remained below that of the temporal-only model. This result suggests that selecting features individually according to correlation may discard complementary information. Temporal features that are weak when considered alone may still become useful when combined within a regression model. The strong performance of linear regression is also noteworthy. More complex nonlinear and ensemble models did not outperform it for the temporal feature set. This may indicate that the selected temporal descriptors have already transformed the raw fNIRS response into a compact, approximately linear representation of glucose-associated dynamics in the physiological relevant range.

## V Limitations

Some limitations should be considered when interpreting these findings. The regression analysis was performed on glucose-bin-averaged observations. Binning reduced trial-dependent variability and improved the stability of the fitted models, but it also reduced the effective sample size and may have produced optimistic performance estimates. The reported results should therefore be interpreted as proof-of-concept glucose range estimation rather than validated individual glucose prediction. External testing on unaggregated participant measurements is required.

The reference glucose values were obtained using a finger-prick glucometer with measurement accuracy of *±*15 mg/dL rather than a laboratory analyzer. Glucometer measurement uncertainty and the time interval between glucose measurement and fNIRS acquisition may have introduced additional variation.

## VI Conclusion

In this study, we use a previously reported wearable fNIRS system, combined with a standardized voluntary breath-hold challenge to measure and report blood glucose. Our approach differs from earlier work in four ways. First, the breath-hold serves as a controlled Cerebrovascular probe, allowing the response to be compared across sessions. Second, short-separation channels are used to separate superficial from cortical signals. Third, we extract interpretable temporal, spectral, and morphological features rather than relying on black-box models. Fourth, we compare four feature configurations in regression models (significantly correlated features, temporal features, their combination, and all extracted features) and report error and agreement analyses at the glucose-bin level, across 52 sessions from 30 participants (115–243 mg/dL). Thus, we probed whether glucose-related information is present in the breath-hold fNIRS response; if so, can we use this association to measure the blood glucose level in a more controlled manner.

Further, we also show that voluntary breath-hold-evoked prefrontal fNIRS signals exhibit reproducible characteristics that are associated with contemporaneously measured blood glucose. Glucose-related information was distributed across the temporal, spectral, morphological, and complexity properties of the HbO, Hb, and HbT signals and differed among short, long, and corrected-long channels.

Among the evaluated feature configurations, temporal descriptors of the breath-hold response provide accurate glucose estimation. These findings support the use of task-evoked fNIRS as an indirect, interpretable physiological approach to estimating blood glucose. However, larger and more controlled studies are required before the method can be considered for individual or clinical glucose assessment.

## Ethics Statement

The study was approved by the Institute Human Ethics Committee (IHEC) of the Indian Institute of Science (IISc), Bengaluru.

## Data Availability

Data will be made available upon reasonable request.

