## Supplementary Information for "Breath-Hold-Evoked Cortical fNIRS for Noninvasive Blood Glucose Estimation Using Interpretable Hemodynamic Features"

### Supplementary Figures

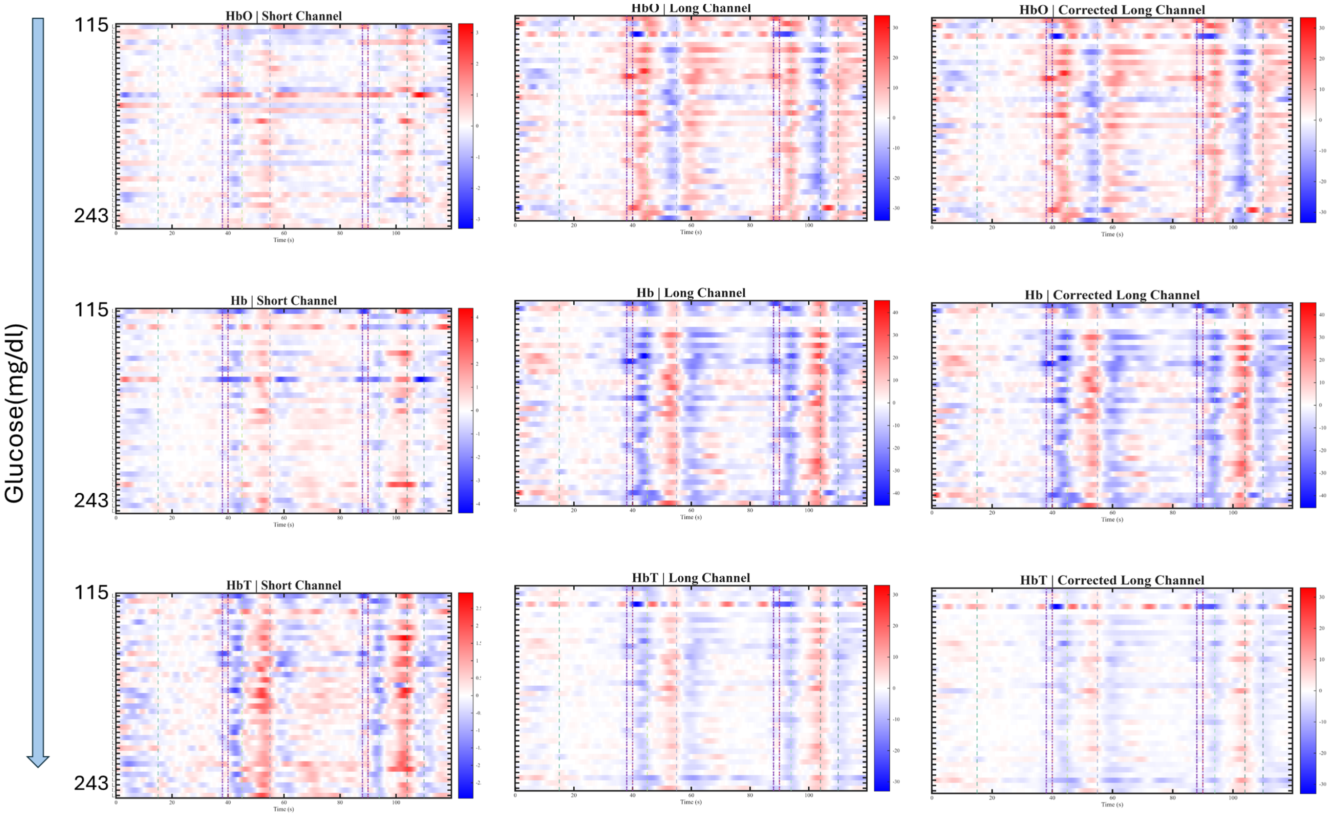



Figure S1: Individual hemodynamic responses and corresponding heatmaps across glucose levels. Heatmaps of HbO, Hb, and HbT responses for the three channel configurations. Rows represent increasing glucose concentration from 115 to 243 mg/dL, and columns represent time during the breath hold protocol. Red and blue indicate positive and negative concentration changes, respectively.

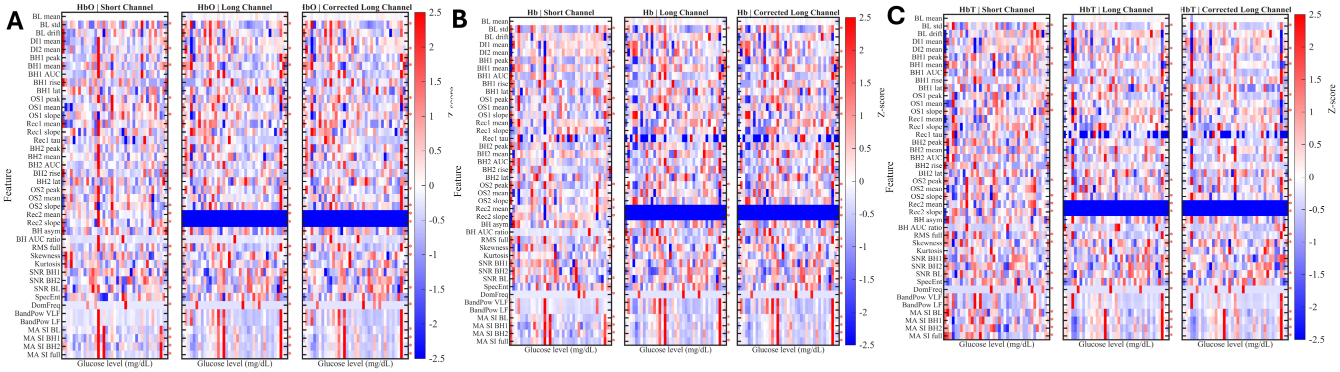



Figure S2: Row-wise z-score maps of extracted fNIRS features across glucose levels. (A–C) Feature maps for HbO, Hb, and HbT, respectively, measured from the short, long, and corrected long channels. Rows represent individual features and columns represent glucose levels. Each value was standardized within its feature row as $z = (x - \mu_f)/\sigma_f$, where $\mu_f$ and $\sigma_f$ are the mean and standard deviation of that feature across glucose levels. Red and blue indicate values above and below the feature mean, respectively. Asterisks mark features showing significant differences across glucose levels by ANOVA ($p < 0.05$).

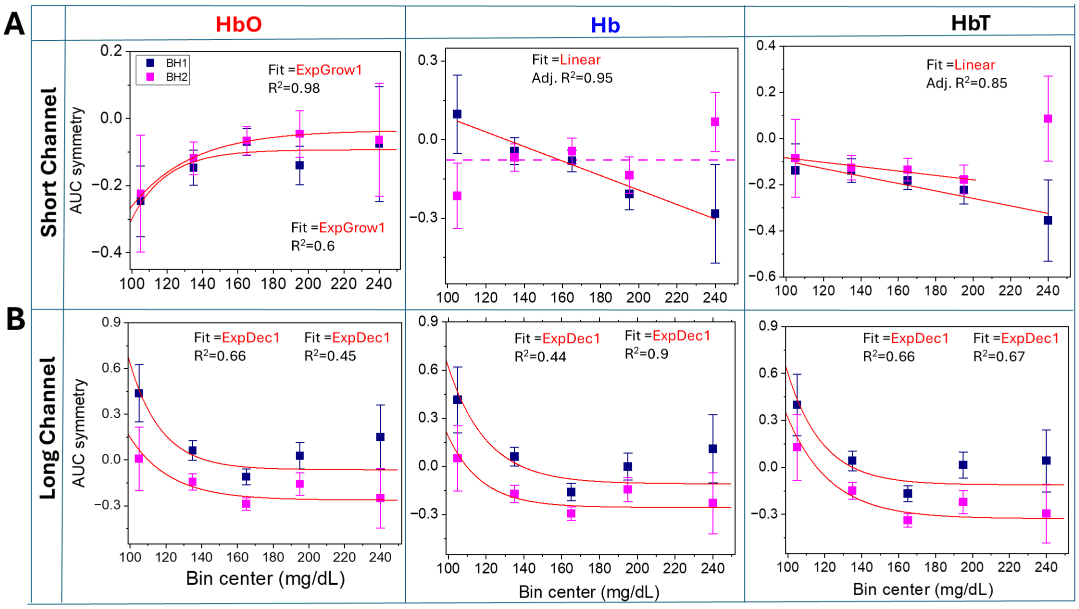


Figure S3: Glucose-dependent AUC asymmetry and inter-channel correlation. (A, B) AUC asymmetry for the first (BH1, blue) and second (BH2, magenta) breath hold responses in the short and long channels, respectively, for HbO, Hb, and HbT. The selected fit type, $R^2$, adjusted $R^2$, and $p$-values are shown within the panels.

Table S1: fNIRS Features Grouped by Extraction Operation

| Category | Feature names | Operational notes / units |
| --- | --- | --- |
| Baseline (BL) | BL mean; BL standard deviation; BL drift | Baseline epoch; mean and SD in nM; least-squares drift in nM/s |
| Deep inhalation (DI) | DI1 mean; DI2 mean | Mean concentration in respective deep-inhalation epochs (nM) |
| Breath hold 1 (BH1) | Peak; mean; absolute AUC; rise slope; peak latency | Peak (nM), mean (nM), AUC (nM·s), rise (nM/s), latency (s) |
| Overshoot 1 (OS1) | Peak; mean; slope | Peak and mean (nM); epoch least-squares slope (nM/s) |
| Recovery 1 | Mean; slope; exponential time constant $\tau$ | Mean (nM), slope (nM/s), $\tau$ (s) |
| Breath hold 2 (BH2) | Peak; mean; absolute AUC; rise slope; peak latency | Definitions corresponding to BH1, applied to second event |
| Overshoot 2 (OS2) | Peak; mean; slope | Definitions corresponding to OS1, applied to second event |
| Recovery 2 | Mean; slope | nM, nM/s |
| BH morphology | BH response asymmetry; BH AUC ratio | Dimensionless; specific denominators and $\epsilon$ are given in Table S2 |
| Full trace | RMS; skewness; kurtosis | Conventional summary statistics; RMS in nM; others dimensionless |
| Signal-to-noise | Response SNR BH1, BH2; baseline SNR | dB. |
| Spectral | Spectral entropy; dominant frequency; VLF and LF band powers | Entropy (bits), dominant frequency (Hz), power ($nM^2$) |
| Moving-average smoothness | MA-SI in baseline, BH1, BH2, full trace | Dimensionless; same MA-SI operation evaluated on four windows |

*Note:* All features were originally evaluated per accepted trial, chromophore (HbO, Hb, HbT), and channel configuration (short, long, corrected long), unless otherwise stated. Phase windows remain in main-manuscript Table I.

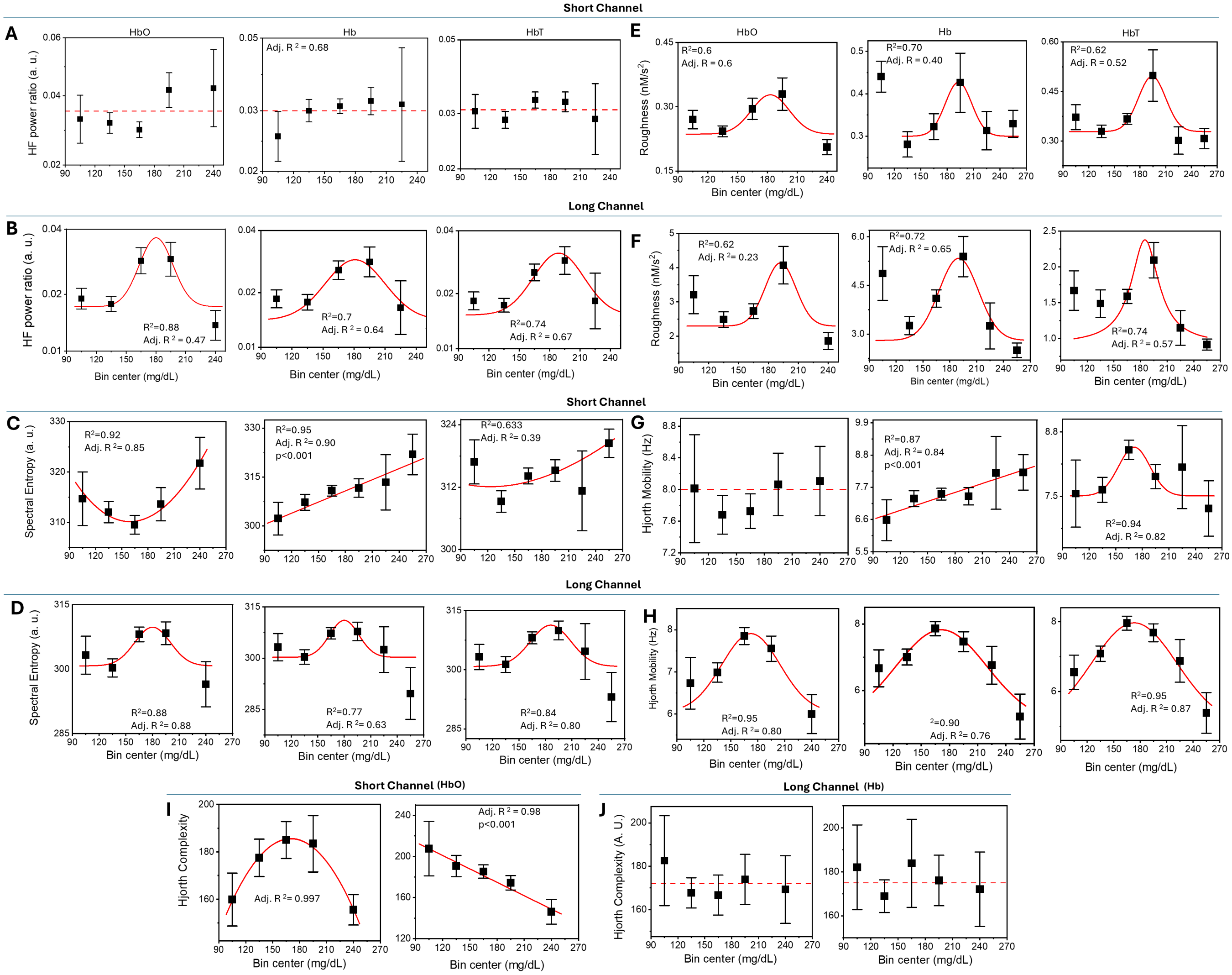


Figure S4: Glucose-dependent variation in temporal and spectral characteristics of the fNIRS signals.(A, B) High-frequency power ratio for short and long channels, respectively. (C, D) Spectral entropy for the short and long channels, respectively. (E, F) Signal roughness for HbO, Hb, and HbT in the short and long channels, respectively. (G,H) Hjorth mobility for the corresponding signals and channels. (I,J) Hjorth complexity of HbO and Hb in the short and long channels, respectively. Red curves show the fitted glucose-dependent trends. Model $R^2$, adjusted $R^2$, and significance values are shown where applicable.

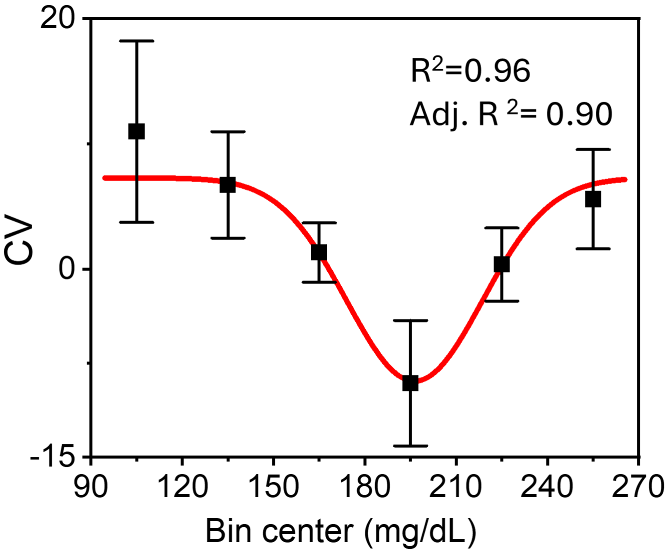


Figure S5: Glucose-associated variability of fNIRS signals. Coefficient of variation of HbT in the long channel.

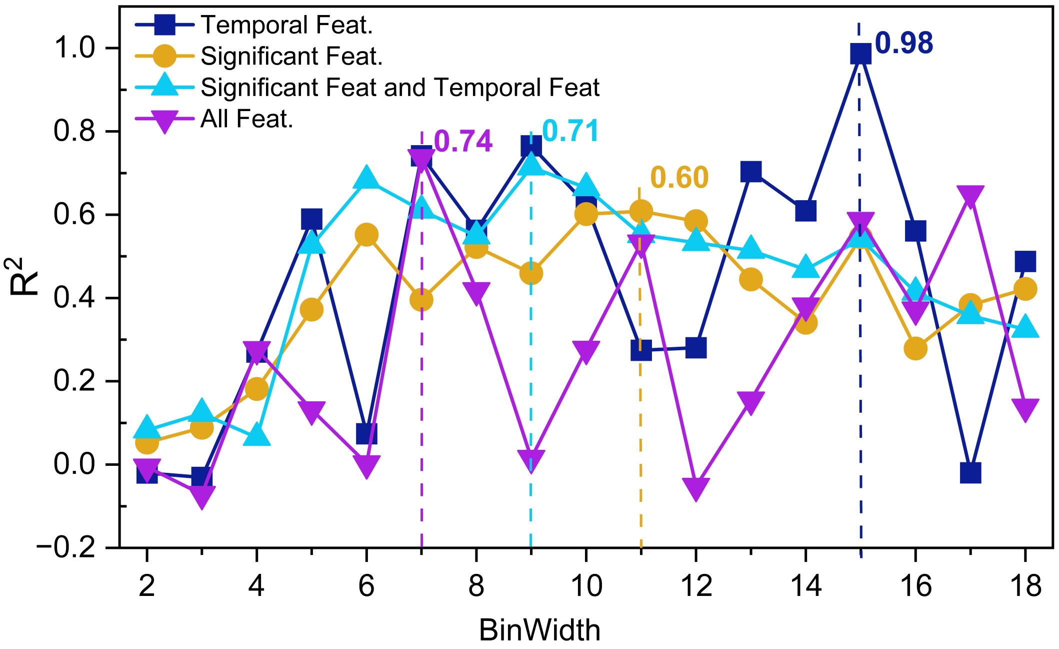


Figure S6: Effect of glucose bin width on regression performance. Best leave-one-out cross-validated $R^2$ obtained at each tested bin width for significantly correlated features (yellow), temporal features (blue), the combined feature set (sky blue), and all features, including non-significant ones (violet). Vertical dashed lines mark the selected bin widths of 11, 15, 9, and 7 mg/dL, respectively.

Table S2: Implementation-Specific Definitions

| **Metric** | **Compact operational definition** |
| --- | --- |
| BH peak | Sample of greatest absolute magnitude within BH window. |
| BH rise slope | $\dfrac{P_{\mathrm{BH}} - x_{\mathrm{start}}}{t_{\mathrm{peak}} - t_{\mathrm{start}} + \epsilon}$ |
| BH response asymmetry | $\dfrac{\mu_{\mathrm{BH1}} - \mu_{\mathrm{BH2}}}{\lvert\mu_{\mathrm{BH1}}\rvert + \lvert\mu_{\mathrm{BH2}}\rvert + \epsilon}$ |
| BH AUC ratio | $\dfrac{\mathrm{AUC(BH1)}}{\mathrm{AUC(BH2)} + \epsilon}$ |
| Within-BH AUC asymmetry | $\dfrac{A_{\mathrm{first}} - A_{\mathrm{second}}}{A_{\mathrm{first}} + A_{\mathrm{second}} + \epsilon}$ |
| Recovery $\tau$ | $x(t) = c + A \exp[-(t - t_0)/\tau]$ |
| Response SNR (BH1/BH2) | $20 \log_{10} \left( \dfrac{\lvert\mu_{\mathrm{BH}}\rvert}{\sigma_{\mathrm{BL}} + \epsilon} \right)$ |
| Baseline SNR | $10 \log_{10} \left( \dfrac{\mu_{\mathrm{BL}}^2}{\sigma_{\mathrm{BL}}^2 + \epsilon} \right)$ |
| Spectral entropy | $-\sum_k p_k \log_2 p_k$, $p_k = \dfrac{\mathrm{PSD}_k}{\sum_k \mathrm{PSD}_k + \epsilon}$ |
| High-frequency power ratio | $\sum \mathrm{PSD}(f)$ for $0.25 \leq f \leq 4.99$ Hz / $\sum \mathrm{PSD}(f)$ over all $f$. Welch PSD (64-sample Hanning window, 50% overlap, 256-point FFT, $f_s = 10$ Hz) of the baseline segment (**[15–30]** s) of the unfiltered signal, before moving-average smoothing and band-pass filtering. This band contains cardiac, respiratory and instrument components. |
| Inter-BH slope | Least-squares slope from end of OS1 to onset of BH2. |
| Channel peak lag | $t_{\mathrm{peak,long,BH1}} - t_{\mathrm{peak,short,BH1}}$ |
| Lag-1 autocorrelation | Lag-1 autocorrelation of full baseline-centered trace. |
| Response sensitivity | $V_{\mathrm{p}}/[(\mathrm{SD}_{\mathrm{BL}})\,\tau_{\mathrm{BL}}]$, $V_{\mathrm{P}}$ = Normalized mean peak, $\sigma_b$ = standard deviation of the baseline, $\tau_b$ = baseline duration |
| Additional SNR indices | Peak-deviation SNR1; combined-noise SNR2. |
| MA-SI | $\mathrm{Mean} \left[ \dfrac{\mathrm{MA}(x^2)}{\mathrm{MA}(x)^2} - 1 \right]$ |
| Signal roughness | $\mathrm{mean}(\lvert x[n+2] - 2x[n+1] + x[n]\rvert)$, in nM |
| Hjorth mobility | $\mathrm{SD}(x')/\mathrm{SD}(x)$ |
| Hjorth complexity | $[\mathrm{SD}(x'')/\mathrm{SD}(x')] \,/\, [\mathrm{SD}(x')/\mathrm{SD}(x)]$ |
| CV | $\mathrm{SD}(x)/\lvert\mathrm{mean}(x)\rvert$ |
